# Ammonia volatilization distorts measurements of nitrogen limitation on microplates

**DOI:** 10.64898/2026.12.01.770627

**Authors:** Rachana Rao Battaje, Michael Manhart

## Abstract

Measuring microbial growth in microplates is a core approach of modern microbiology, for example, to test the ability of microbes to grow in different nutrient or antibiotic conditions. These experiments typically assume that each well represents a chemically independent environment. However, we demonstrate that standard plate lids do not maintain this isolation with respect to ammonium in the wells: the shared headspace permits gaseous ammonia to diffuse between wells, so that microbes in wells without any nitrogen can still grow if ammonium is inoculated into other wells on the same plate. We show that standard ammonium chloride medium volatilizes to form gaseous ammonia at physiological temperature and pH, diffuses through the headspace, and is captured by nitrogen-free wells. We quantify the loss of ammonium within a source well over time and demonstrate the diffusion of ammonia across wells. Crucially, this inter-well ammonia transport confounds measurements of nitrogen limitation, distorting the relationship between apparent nitrogen availability and biomass yield in ways that cannot be corrected by a rescaling. We show that these effects can be prevented by using membrane seals instead of lids. While we demonstrate these results in *Escherichia coli* as a test case, they are general across microbial species since they depend only on the physico-chemical properties of ammonium and the liquid media. These findings highlight the critical importance of well-to-well independence in microbial growth measurements on microplates.

## Introduction

Microbial growth measurements (e.g., as optical density (OD), fluorescence, or luminescence) over time in microplates are the workhorse of microbiology, enabling high-throughput measurements for nutrient use testing (1–4), antibiotic susceptibility testing (5–7), mutant fitness assays (8, 9), and many food and industrial microbiology applications (10–12). Adherence to established best practices for these experiments is essential to ensure reliable results (8, 13–16). Growth measurements are sensitive to a range of factors including size and physiological state of the inoculum, incubation conditions, and instrument-to-instrument variation (13, 14).

Central to these microplate assays is the assumption of isolation between wells: that each well is subject to independent conditions of media composition, temperature, and aeration. To maintain this isolation, microplates are typically covered with either polystyrene lids, which limit evaporation and contamination while permitting some air flow, or breathable membrane seals, which maximize aeration but are more prone to evaporation (16, 17). Variations between inner and outer wells (the ‘edge effect’) have been recognized since the 1990s (18), and documented sources of inter-well discrepancy have since grown to include evaporation (13, 16, 17) and temperature gradients (19–21), which can lead to variations in enzyme activity (20). Modified heating methods (19), careful layout design (22), and pre-incubation at ambient temperature (21) are reported to reduce the edge effect but do not reinforce the isolation between the well environments. Without well-to-well isolation, contamination by volatile compounds and/or gaseous exchange occurring via the shared headspace above the plate can be a potential source of experimental error (23–25). Volatile products, such as ammonia, released from organisms can influence the growth of other organisms, mediating communication (26), altering antibiotic resistance (27), and promoting biofilm formation (28). However, the impact of such well-to-well crosstalk on quantitative growth measurements in microplates has not been characterized.

While measuring *E. coli* growth across ammonium concentrations to quantify nitrogen limitation (3), we observed unexpected growth in wells without nitrogen in the media when situated adjacent to wells containing ammonium-rich media. In an aqueous solution at physiological pH, ammonium chloride (NH_4_Cl) can undergo a temperature-dependent shift in acid-base equilibrium, releasing ammonia gas into the headspace (29). We therefore hypothesized that gaseous ammonia diffuses out of ‘source’ wells and into nitrogen-free ‘sink’ wells, where it supports growth. To our knowledge, however, no previous reports have identified gaseous ammonia spontaneously released from standard ammonium chloride media as a nitrogen source capable of supporting the growth of physically separated microbial populations.

In this report, we quantify the impact of gaseous ammonia transport on microbial growth. We first demonstrate that ammonia moves between wells by showing that its effect depends on the distance between wells and on whether plates are covered with lids or membrane seals. We also show that the ammonium in the source wells is depleted over time, consistent with the growth of new biomass in the sink wells. We then show how inter-well ammonium transport distorts measurements of nitrogen limitation across wells, by reducing apparent limitation at low nitrogen concentrations and falsely implying toxicity at high concentrations. These results identify gaseous ammonia exchange as a major but previously unrecognized source of error in nutrient-based growth measurements, one that can arise even from cell-free blank wells containing ammonium medium, with broad implications for how such experiments are designed and interpreted.

## Results

### Gaseous ammonia supports growth in physically isolated microbial populations

To test the hypothesis that gaseous ammonia can volatilize out of wells on microplates to promote microbial growth in wells initially without nitrogen, we measured growth of *E. coli* in nitrogen-free ‘sink’ wells that varied in distance from a single nitrogen-containing ‘source’ well (Fig. 1a), with either standard polystyrene lids (which leave some shared headspace above wells) or membrane seals (which isolate the headspace of each well and have been reported to reduce contamination by volatile compounds (23); Fig. 1b). Source wells contained 40 mM ammonium chloride (NH_4_Cl) in minimal M9 medium, while sink wells contained M9 medium with glucose as the sole carbon source but no nitrogen source (Methods). We inoculated only the sink wells with cells. We observed a clear distance-dependent effect on growth in sink wells when plates were lidded (Fig. 1c) but no growth in sink wells with seals (Fig. 1d; individual replicates in Fig. S1 and SI Dataset).

**Figure 1:**
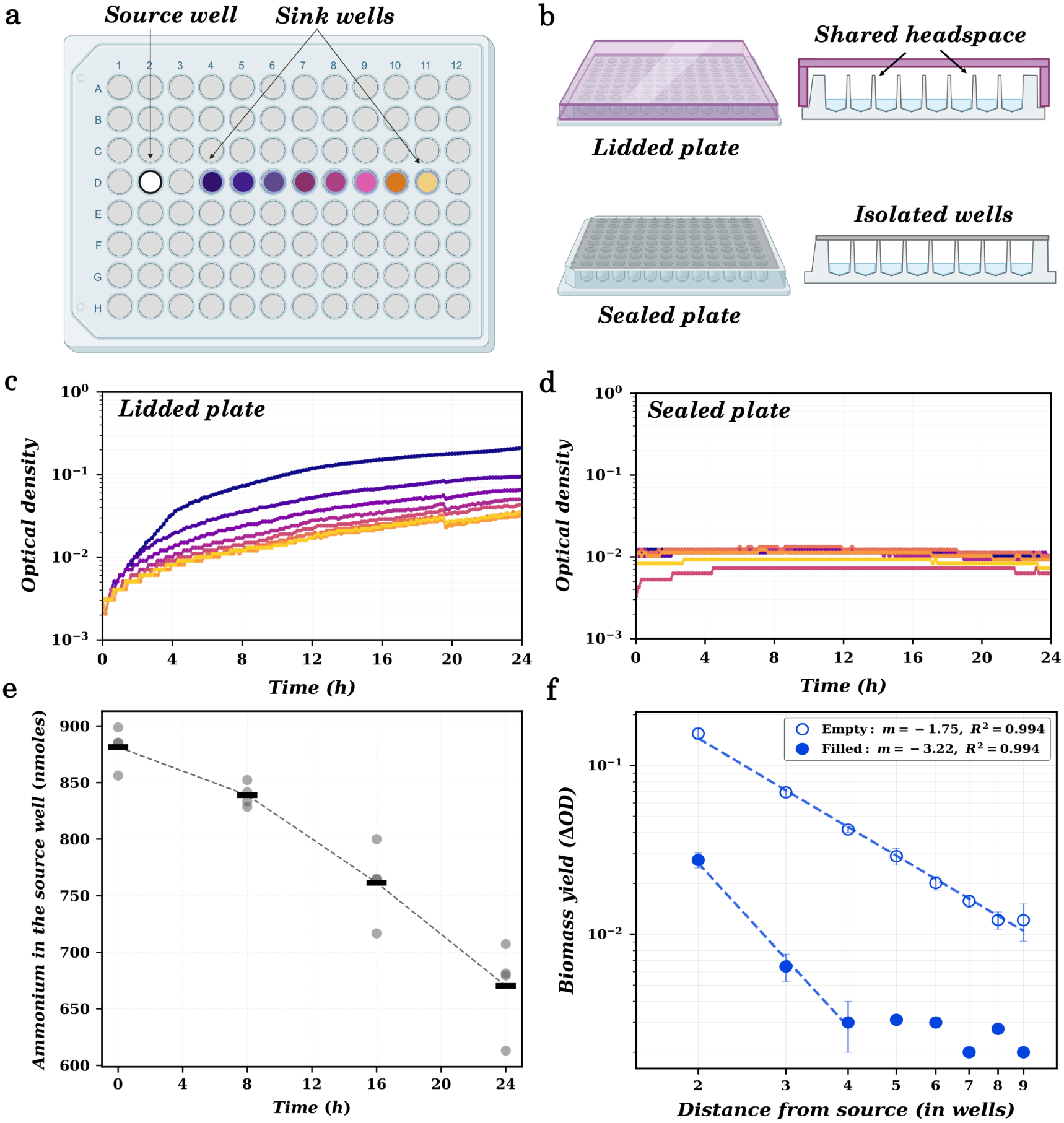
Volatile ammonia diffuses between microplate wells under standard lids. (a) Experimental layout identifying source well (ammonium-rich) and recipient sink wells (nitrogen-free; colors indicate distance from source). (b) Schematic comparison of the shared headspace between microplate wells with lids vs. seals. (c) Representative growth curves (optical density at 600 nm vs. time) showing nitrogen-supported growth in sink wells in lidded plates (see Fig. S1 for replicates). (d) Same as (c) but for sealed plates. (e) We quantified ammonium loss in the source well using *E. coli* growth as a reporter for bioavailable nitrogen (Methods). Black bars represent the mean of four independent replicates (grey circles). (f) Log-log plot of biomass yield vs. distance of sink wells from the source when the surrounding wells are empty (open circles) or filled with aqueous medium (closed circles). The regression (slope *m, R*^2^) is restricted to the scaling regime for the plate with filled surrounding wells, as data points at greater distances (*>*4) plateaued at low ΔOD (*<*0.003) masking the biological gradient. Error bars represent standard deviation of three independent replicates (Fig. S5).

To understand the mechanism of nitrogen transfer, we considered the physico-chemical drivers of ammonia volatilization from aqueous NH_4_Cl. In solution, ammonium is in a pH-dependent equilibrium with dissolved ammonia:

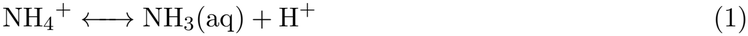

Both higher pH and higher temperature shift this equilibrium toward volatile NH_3_ (29–31). At 37 °C and the near-neutral pH of M9 medium (7.1± 0.3; Methods, SI Dataset), these effects combine to release enough NH_3_ into the gas phase that diffuses to the neighboring wells. As NH_3_ in a source well is lost, the remaining dissolved NH_4_^+^ replenishes it, sustaining a steady flux of nitrogen out of the well. Consistent with this, cultures in nitrogen-free wells showed no significant growth when the adjacent well contained NH_4_Cl in unbuffered water (pH 5.2 ±0.4; Fig. S2, SI Dataset), where, even at 37 °C, ammonium remains almost entirely in the non-volatile NH_4_^+^ form (29).

To test whether this transport occurred via gaseous diffusion rather than the physical movement of aerosols during shaking, we used fluorescein as a non-volatile tracer to track potential media migration. We added fluorescein to the source wells containing ammonium media and monitored the neighboring nitrogen-free sink wells for 24 hours (Fig. S3, SI Dataset). We detected no well-to-well transfer of fluorescence, effectively ruling out aerosolization or the physical movement of liquid droplets. This confirmed that the transport mechanism was driven by the gaseous diffusion of a volatile compound rather than any form of liquid-phase exchange. To confirm that nitrogen specifically was being lost to the headspace via volatilization, we measured the ammonium remaining in the source wells over a 24-hour period using *E. coli* as a bio-reporter (Methods). We collected media from the source wells at 0, 8, 16, and 24 hours of incubation, measured the volume to correct for evaporation, inoculated *E. coli* into these samples, and allowed them to reach maximum biomass. To ensure that changes in the ammonium concentration translated into measurable changes in *E. coli* growth, we used an initial concentration of ∼4 mM NH_4_Cl in the source well, which previous work showed is within the range of ammonium concentrations that limit biomass growth of *E. coli* (3). Using a standard curve to determine the amount of new biomass grown per unit ammonium (Fig. S4) and correcting for evaporation (Methods, SI Dataset), we determined the residual ammonium concentration in the source well at each time point. Our results show a consistent decline in ammonium over time (Fig. 1e), further indicating that ammonia is volatilizing out of the source well.

If ammonia transport occurs via diffusion through the shared headspace and subsequently gets absorbed into the aqueous medium, how does the presence of media in intermediate wells affect transport efficiency? When the surrounding wells were empty, the biomass yield in the sink wells scaled with distance from the source as a power law with exponent ≈ −1.75 (Fig. 1f, open circles; individual replicates in Fig. S5 and SI Dataset); compare this to an exponent of –2 from classical diffusion. On the other hand, when the surrounding wells contained nutrient-free M9 medium, we see a sharper decline in biomass yield as a function of distance (Fig. 1f, closed circles; individual replicates in Fig. S5 and SI Dataset), since presumably more ammonia was absorbed into the intermediate wells rather than into the measured sink well where it triggered biomass growth. This result indicates that ammonia uptake by sink wells is a passive physical process: any aqueous medium in the headspace path absorbs ammonia, regardless of whether it contains cells. Once volatilized, ammonia is thus captured by simple dissolution, rather than by active microbial uptake, and becomes available as a nitrogen source only incidentally.

### Inter-well ammonia crosstalk confounds quantitative nitrogen limitation measurements

An important type of experiment on microplates where ammonia volatilization matters is quantitative measurements of nitrogen limitation (3, 32), which are important in microbial ecology and physiology (33). To determine the effect of ammonia volatilization on the apparent limitation outcomes, we compared the growth parameters derived from sealed versus lidded plates in a standard nitrogen-limitation experiment (Fig. 2a, Methods). The experiment used a single row of wells with a gradient of NH_4_Cl (0 to 40 mM), while surrounding wells contained nitrogen-free media. We inoculated all wells with *E. coli*. Growth of *E. coli* in the test wells over 24 hours revealed a stark divergence in OD obtained between lidded and sealed configurations due to ammonia volatilization (Fig. 2a).

**Figure 2:**
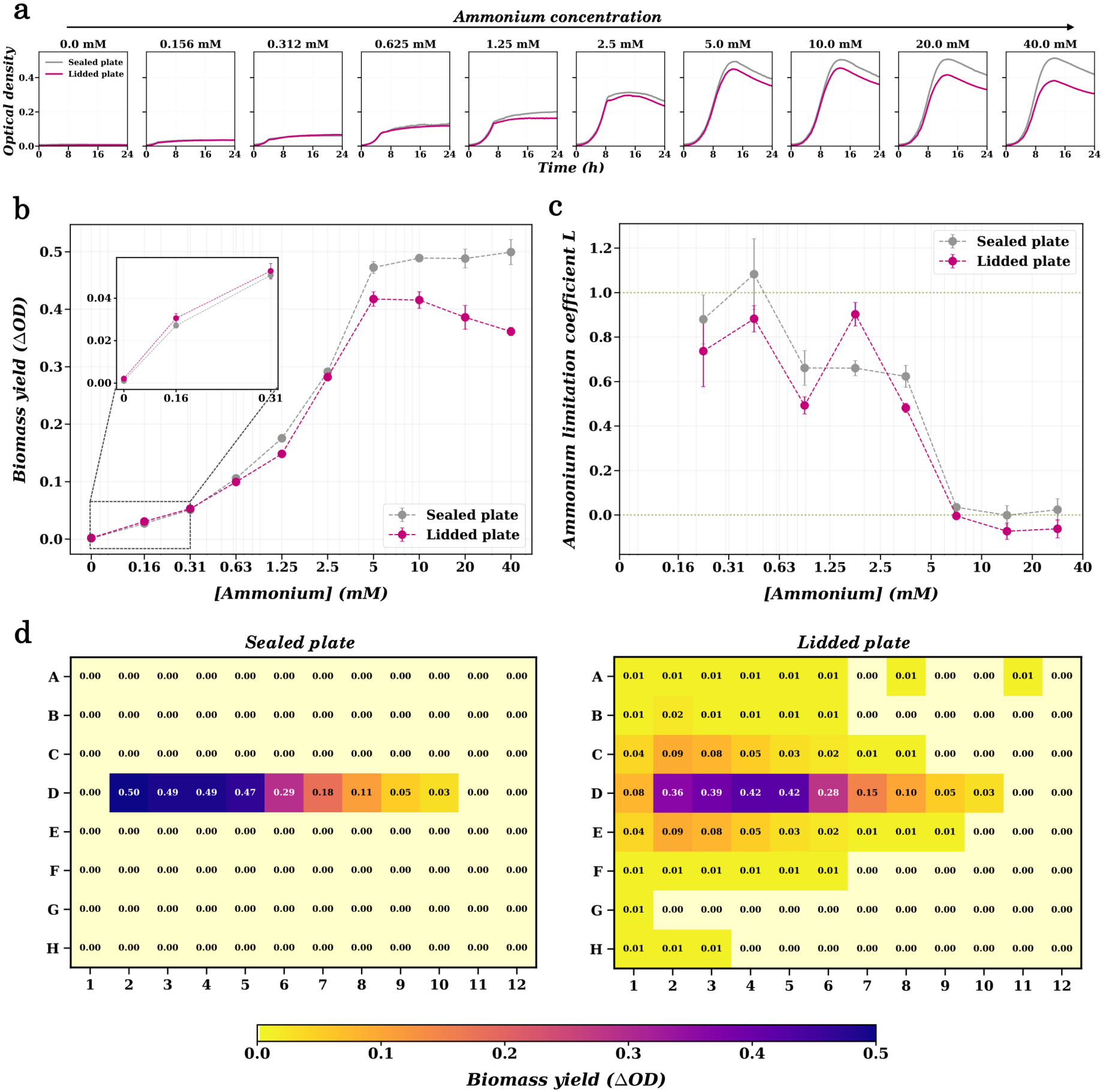
Ammonia crosstalk introduces artifacts in nitrogen limitation assays. (a) Growth curves (OD at 600 nm vs. time) of *E. coli* across a gradient of initial ammonium chloride concentrations (top), comparing lidded (pink) and sealed (grey) plates. (b) Biomass yield as a function of initial ammonium concentration. Error bars represent standard deviation of four independent replicates. The inset zooms into the data at low ammonium concentrations and low OD to highlight the differences between sealed (grey) and lidded (pink) plates. (c) Ammonium limitation coefficient (*L*) plotted against ammonium concentration for sealed (grey) and lidded (pink) plates. The expected values for *L* range from 0 to 1, indicated by horizontal dashed lines. (d) Spatial heatmaps of biomass yield (mean of four replicates) in test wells (D2–D11) and surrounding wells. Test wells contained an ammonium chloride gradient (40 mM in D2 to 0 mM in D11), while surrounding wells were nitrogen-free but contained cells and glucose medium. In lidded plates, surrounding wells show biomass accumulation, demonstrating a lack of well-to-well isolation. In contrast, sealed plates maintain isolation with growth confined to the test wells.

Plotting the final biomass yield as a function of initial ammonium concentration (Fig. 2b, Methods), we see that ammonia volatilization increases apparent yield at low concentrations (due to transport of ammonia into these wells) but decreases apparent yield at high concentrations (due to the transport of ammonia out of these wells). Because this error is non-linear and depends on the concentration of neighboring wells, it cannot be corrected with a simple rescaling.

To determine how this distortion affects the biological interpretation of nutrient limitation, we compared the ammonium yield limitation coefficients, *L*, inferred from lidded and sealed plates (Fig. 2c). The yield limitation coefficient is defined as the relative change in growth yield for a given relative change in initial resource concentration (3):

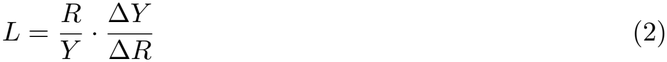

where *Y* is the biomass yield and *R* is the concentration of the resource (i.e., ammonium). We typically expect *L* to range from 0 (when *R* is high and the yield no longer depends on it) to 1 (when *R* is low and yield is proportional to it). Thus, at very low initial concentrations of ammonium, we expect *L*≈ 1, which is indeed the case for sealed plates (Fig. 2c). However, *L* inferred from the lidded plates is significantly lower, which would imply that ammonium is not the sole limiting nutrient even at very low initial concentrations. As the initial ammonium concentration increases, *L* from the sealed plate decreases until it saturates at zero, as expected (yield becomes independent of ammonium concentration), while *L* in the lidded plate drops below zero, implying that high initial ammonium concentrations are toxic (Fig. 2c). The latter effect, however, is because so much of the initial ammonium has volatilized out of those wells that the actual ammonium concentration available for growth is much lower. Indeed, by plotting the observed yield across all wells in the plate, even those with no supplied nitrogen outside of the wells with the initial ammonium gradient, we see the clear leakage of ammonium from the gradient wells to the neighboring wells (Fig. 2d).

## Discussion

Our study identifies an important artifact in quantitative microplate growth assays: ammonia volatilizing from ammonium-containing media diffuses through the shared headspace and supports microbial growth in distant wells. This breaks the assumption that each well is a chemically-independent culture, meaning that growth measured in low-nitrogen wells may reflect ammonia leaking from neighboring wells, fundamentally distorting growth readouts. In our nitrogen limitation experiments, we show how this leakage changed the quantitative conclusions drawn from the assay. Because NH_4_Cl is the most common nitrogen source in minimal media, quantitative assessments of nitrogen uptake are highly susceptible to these volatilization issues. In nutrient use profiling, a strain tested on an alternative nitrogen source could appear to use it while actually growing on ammonia from a neighboring ammonium-containing well, giving a false positive result.

Although we tested this phenomenon using *E. coli*, the effect arises from the chemistry of the ammonium-containing medium rather than the biology of the organism. It should therefore apply to any microorganism that can use ammonium as a nitrogen source (28). Because volatilization increases with pH and temperature, the effect is likely weaker in acidic media or at lower incubation temperatures. Many other nutrients routinely used in the laboratory are not appreciably volatile and are unlikely to be transported this way. Other volatile compounds, however, including ammonia produced by microbes themselves (26–28), could cause similar crosstalk.

To prevent artifacts from volatile compounds in microplate assays, we recommend the following measures:

1. Individual well isolation: Replace standard lids with adhesive sealing membranes, so that volatilized ammonia vents out of the plate rather than into neighboring wells. Press seals firmly around each well rim, to prevent gas bypass.
2. Optimization of plate layout and occupancy: Empty wells allow ammonia to travel further across the plate. If lids are necessary, filling intervening wells with nitrogen-free medium lets them absorb ammonia in transit and reduces how much reaches distant experimental wells.
3. Account for pH and temperature-induced volatility in ammonium-based experiments: On any plate containing high-ammonium wells, include wells with cells in nitrogen-free medium to detect well-to-well transfer.

## Methods

### 1. Bacterial strain and growth medium

We used the *E. coli* strain K-12 MG1655 (containing a chromosomal GFP not utilized in this work) in all experiments (34). The growth medium consisted of a standard M9 minimal medium base without nitrogen: 6 g/L Na_2_HPO_4_ (VWR Life Science, 0404, CAS: 7558-79-4), 3 g/L KH_2_PO_4_ (VWR Chemicals, BDH9268, CAS: 7778-77-0), 0.5 g/L NaCl (VWR Chemicals, BDH9286, CAS: 7647-14-5), 1 mM MgSO_4_ (J.T. Baker, 2506-01, CAS: 7487-88-9), and 0.1 mM CaCl_2_ (VWR Life Science, 1B1110, CAS: 10043-52-4). We used glucose (VWR Chemicals, BDH9230, CAS: 50-99-7) as carbon source and NH_4_Cl (VWR Life Science, 0621, CAS: 12125-02-9) as nitrogen source. We measured the pH of the media using pH indicator strips from VWR (CAS: VWRC85413.601) and ColorpHast (CAS: 1095840001) as well as with a standard pH meter. The pH values recorded from each method are recorded in the SI Dataset.

For overnight cultures, we picked multiple colonies from an agar plate (Lysogeny Broth medium) that served as biological replicates and grew them separately for 16 hours at 37 °C under shaking conditions (250 RPM) in 5 mL of the M9 medium specified above with 40 mM each of glucose and NH_4_Cl. We collected cells by centrifugation, washed three times in the base medium without glucose and NH_4_Cl, and resuspended in the same medium to 2X the starting optical density (OD) at 600 nm for the experiments. To inoculate the microplate cultures for the growth curves, we mixed 100 µL of the washed and normalized cell suspension with 100 µL of 2X glucose for a final volume of 200 µL and a starting OD of 0.01.

### 2. Growth measurements in sink wells

For the experiments in Fig. 1a–d, we used two flat-bottom 96-well plates (Greiner Bio-One Cat. No. 655161). We prepared sink wells in a single row (D4 to D11), each with cells and 40 mM glucose in the base medium (no ammonium). The source well was D2 containing 40 mM NH_4_Cl in the base medium. We covered one plate with a lid (Greiner Bio-One Cat. No. 656171) and the other with a seal (Diversified Biotech Breathe-Easy membranes Cat. No. BEM-1). We incubated the plates at 37 °C under shaking conditions (500 RPM) for 24 hours in the BioTek LogPhase 600 plate reader (Agilent Technologies, Inc.), with measurements of OD every 10 min. We obtained growth curves from the raw OD data by performing a background correction using the source well as the blank (Fig. S1).

### 3. Quantification of ammonium depletion via bio-reporter assay

To quantify the loss of ammonium from the source well (D2), we developed a bio-reporter assay using *E. coli* growth as a readout of ammonium concentration (Fig. 1e). We harvested source well media (initially containing ∼4 mM NH_4_Cl) from plates, with the same experimental setup as Fig. 1a,b, at 0, 8, 16, and 24 h. To preserve the total volume for measurement, we collected each time point from a separate, independent plate. We mixed the samples (100 µL) with 100 µL of 2X concentrated cells in glucose-supplemented base medium (starting OD of 0.01). We incubated the cultures in sealed 96-well plates for 24 hours in the plate reader. To convert biomass yield into ammonium concentration, we used a standard calibration curve — constructed by plotting yield (ΔOD) against NH_4_Cl concentration across the linear range (*R*^2^ ≥0.98) — and determined the slope of the linear fit to determine the biomass-to-ammonium stoichiometry (OD/mM) (Fig. S4). To reduce measurement noise, we defined the initial OD as the average OD between 0–10 min and the final OD as the average OD between 10–12 h; the yield ΔOD was the difference between these two averages. We used the biomass-to-ammonium stoichiometry to calculate the ammonium molarity of the harvested media from the source wells. To account for evaporative loss in the source well, we measured the total sample volume by converting from mass using an analytical balance; we verified the volume by volumetric displacement via micropipette. Both methods produced consistent results (SI Dataset). We then calculated the total amount of ammonium (nmoles) by multiplying concentration and volume (Fig. 1e).

### 4. Measurement of ammonia transport efficiency

For Fig. 1f we prepared *E. coli* cells and aliquoted them to one row of sink wells (D4–D11) in 96-well plates as aforementioned. The source well (D2) contained 100 mM NH_4_Cl in base medium. We filled the surrounding wells with the base medium in one plate and left them empty in the other plate. We incubated the plates for 24 hours, obtained growth curves (Fig. S5), and calculated biomass yield ΔOD as aforementioned. We calculated the scaling exponent (*m*) and *R*^2^ by performing a linear regression on the log-log transformed data of biomass yield versus distance (Fig. 1f).

### 5. Estimation of microbial growth in ammonium chloride gradient

For Fig. 2 we prepared a gradient of NH_4_Cl in row D (wells D2–D11) in two 96-well plates, starting at 40 mM in well D2 and decreasing by two-fold increments through well D10, with D11 serving as the 0 mM control. We used a concentration of 40 mM glucose and an *E. coli* inoculum of OD 0.01 across all test and surrounding wells. We covered one plate with a seal and the other with a standard lid, as for the previously described experiments. We incubated the plates at 37 °C for 24 hours and calculated the biomass yield for each well as aforementioned. We calculated the ammonium yield limitation coefficient (*L*) using Eq. 2 between each consecutive pair of initial ammonium concentrations.

