## Supplementary material for "Ammonia volatilization distorts measurements of nitrogen limitation on microplates": SI

### Supplementary Information: Ammonia volatilization distorts measurements of nitrogen limitation on microplates

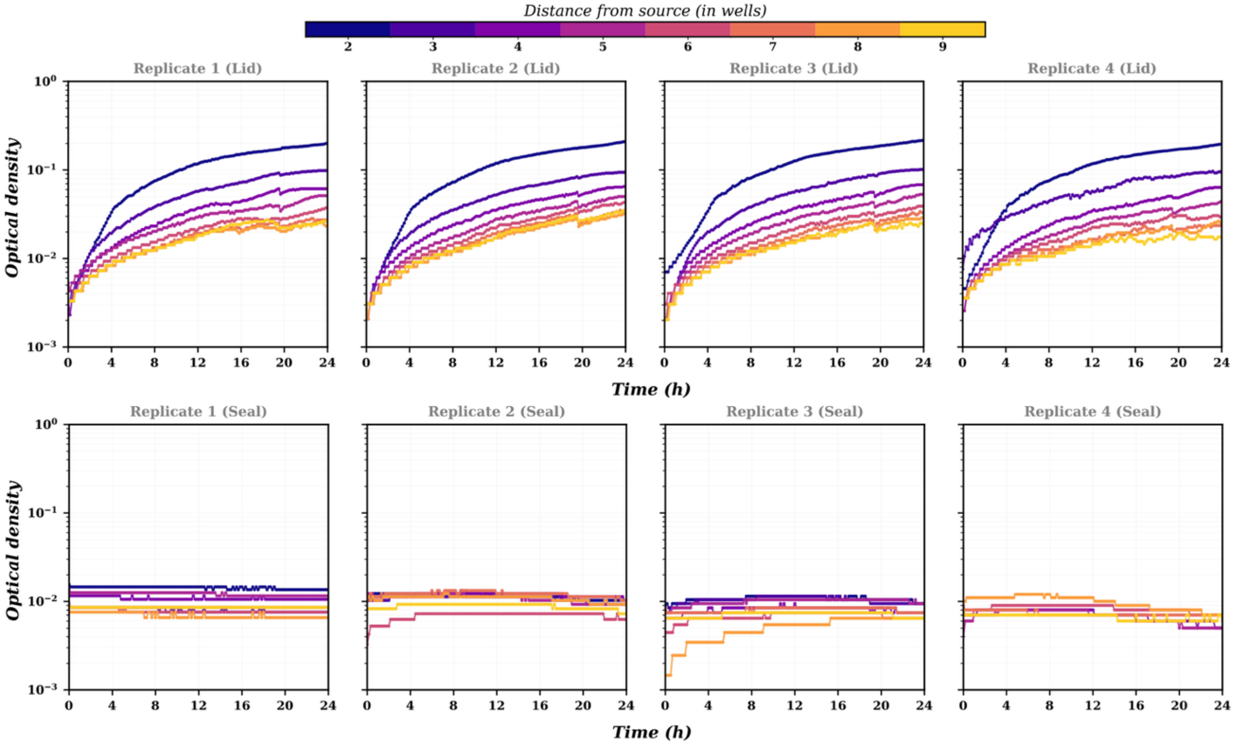



**Figure S1: Individual biological replicates for Fig. 1c,d .** Growth curves (OD at 600 nm versus time) for each biological replicate (Methods). Sink wells showed ammonia-supported growth in lidded plates (top row) and no growth in sealed plates (bottom row).

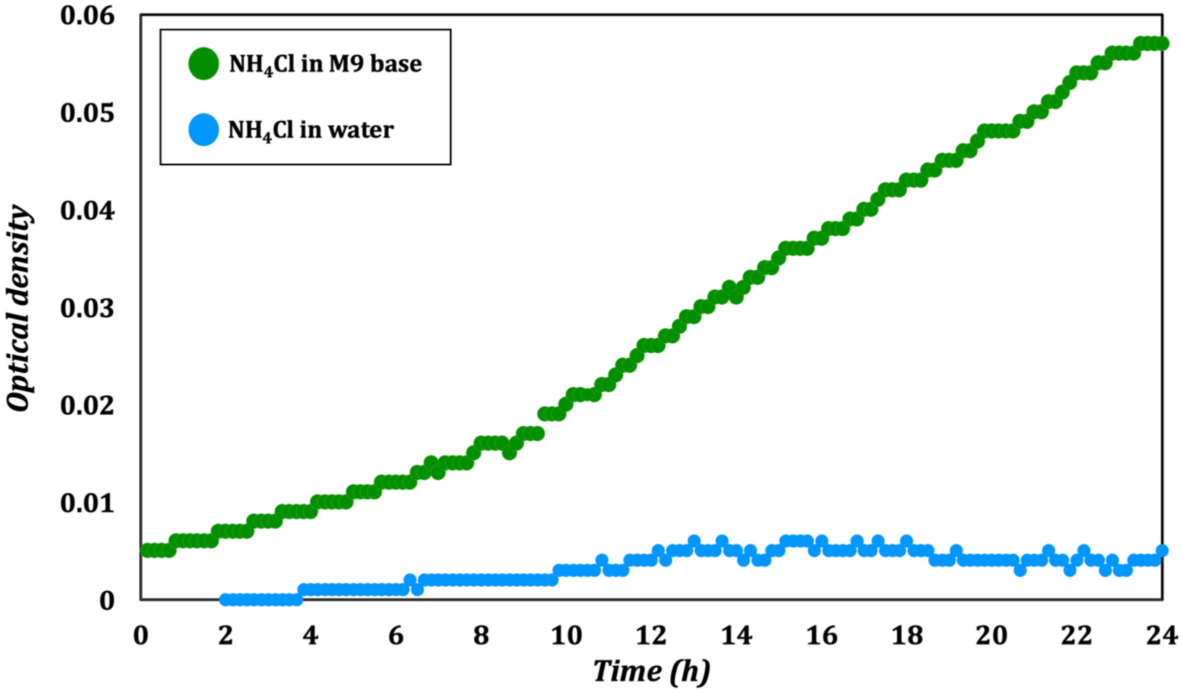


**Figure S2: Ammonia volatilization from the source well depends on pH.** We inoculated sink wells containing nitrogen-free M9 medium at an initial OD of 0.01. The source well contained 40 mM $NH_4Cl$, dissolved either in sterile water or in M9 base (Methods). Ammonia-supported growth in the sink well occurred when $NH_4Cl$ was dissolved in M9 base (green line) but was negligible when $NH_4Cl$ was dissolved in water (blue line).

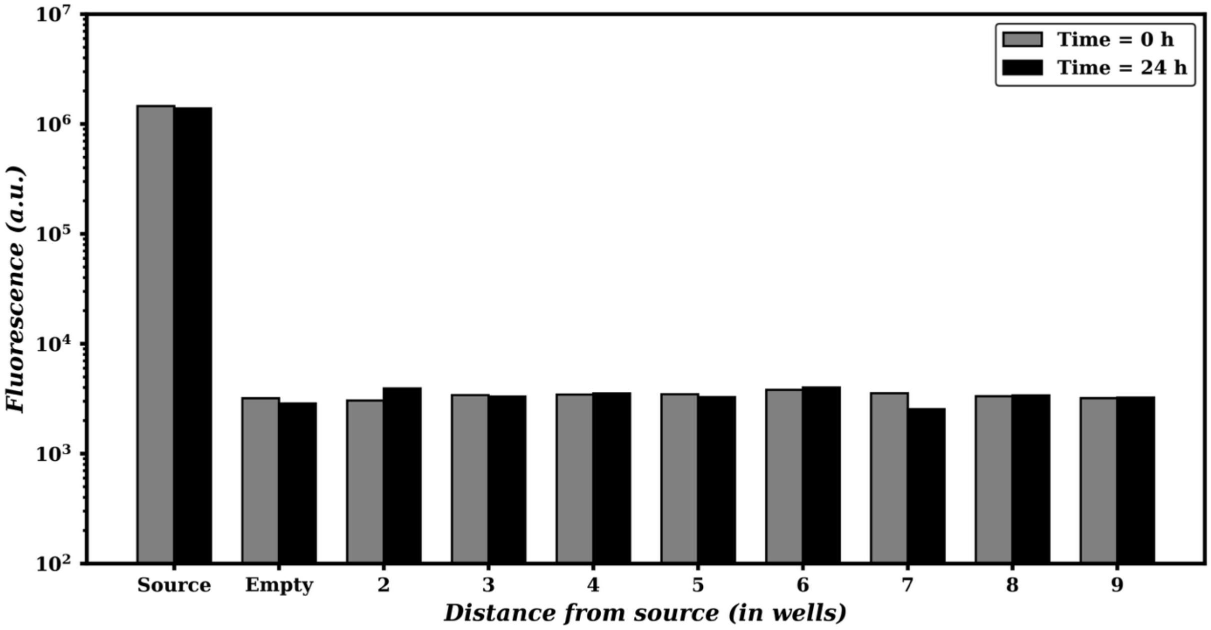


**Figure S3: Fluorescein is not transferred between wells, ruling out aerosol or liquid droplet carryover.** We added fluorescein (10 µM) to a source well containing 200 µL of ammonium-containing M9 medium. We left empty the adjacent well in the same row as a background control, and the remaining sink wells contained 200 µL of ammonium-free M9 medium. After 24 h of incubation (same as Figure 1c), we measured fluorescein fluorescence (excitation at 485 nm, emission at 525 nm) in the source and sink wells using a SpectraMax iD3 platereader (Molecular Devices). Fluorescence in the source well remained unchanged over time and fluorescence in all sink wells was comparable to the background level of the empty well.

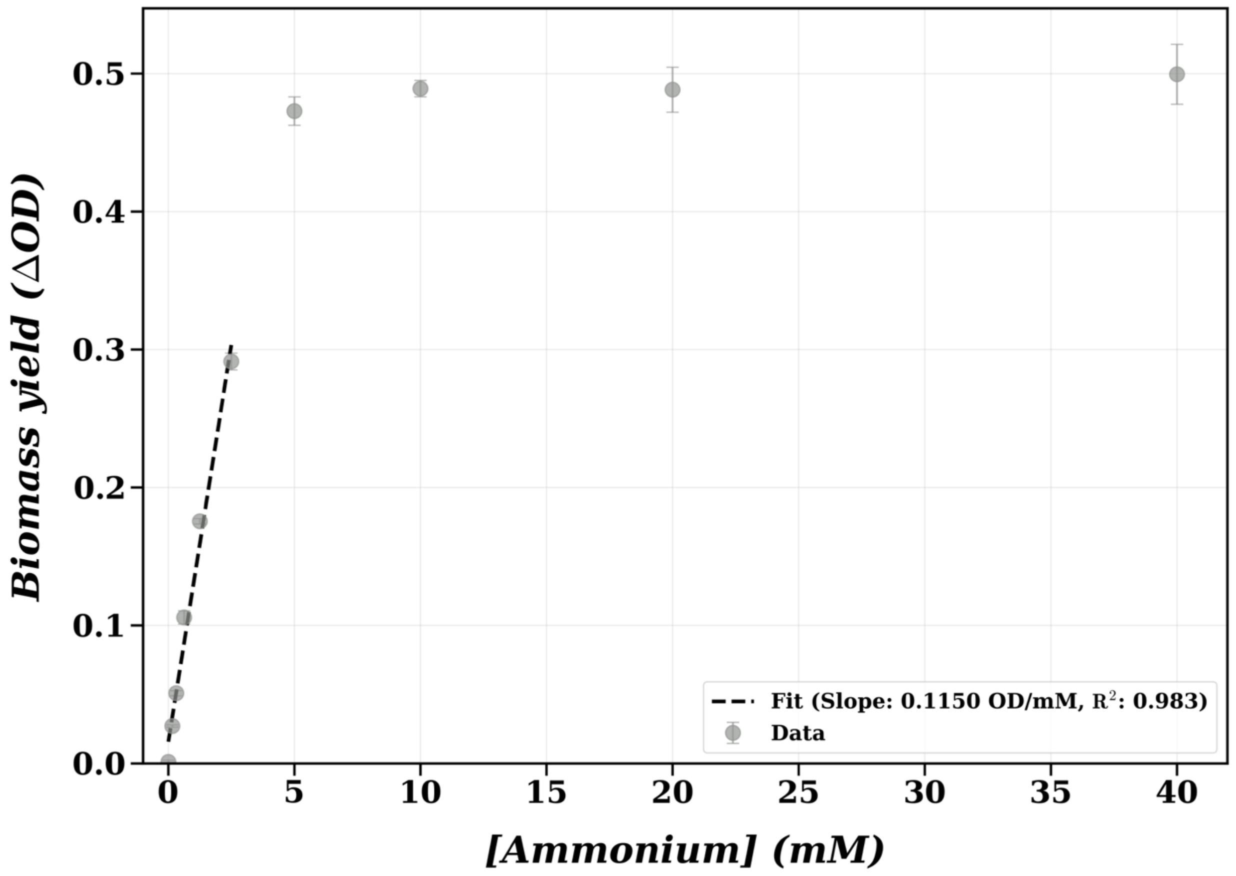


**Figure S4: Standard curve for determining the biomass-to-ammonium stoichiometry.** Biomass yield (ΔOD, calculated as described in Methods) is plotted against initial ammonium concentration. We determined the linear range by adding data points sequentially, starting from the lowest concentration, for as long as $R^2$ remained $\geq 0.98$. We performed ordinary least-squares regression across this range to determine the slope, which we take as the biomass-to-ammonium stoichiometry when ammonium is limiting.

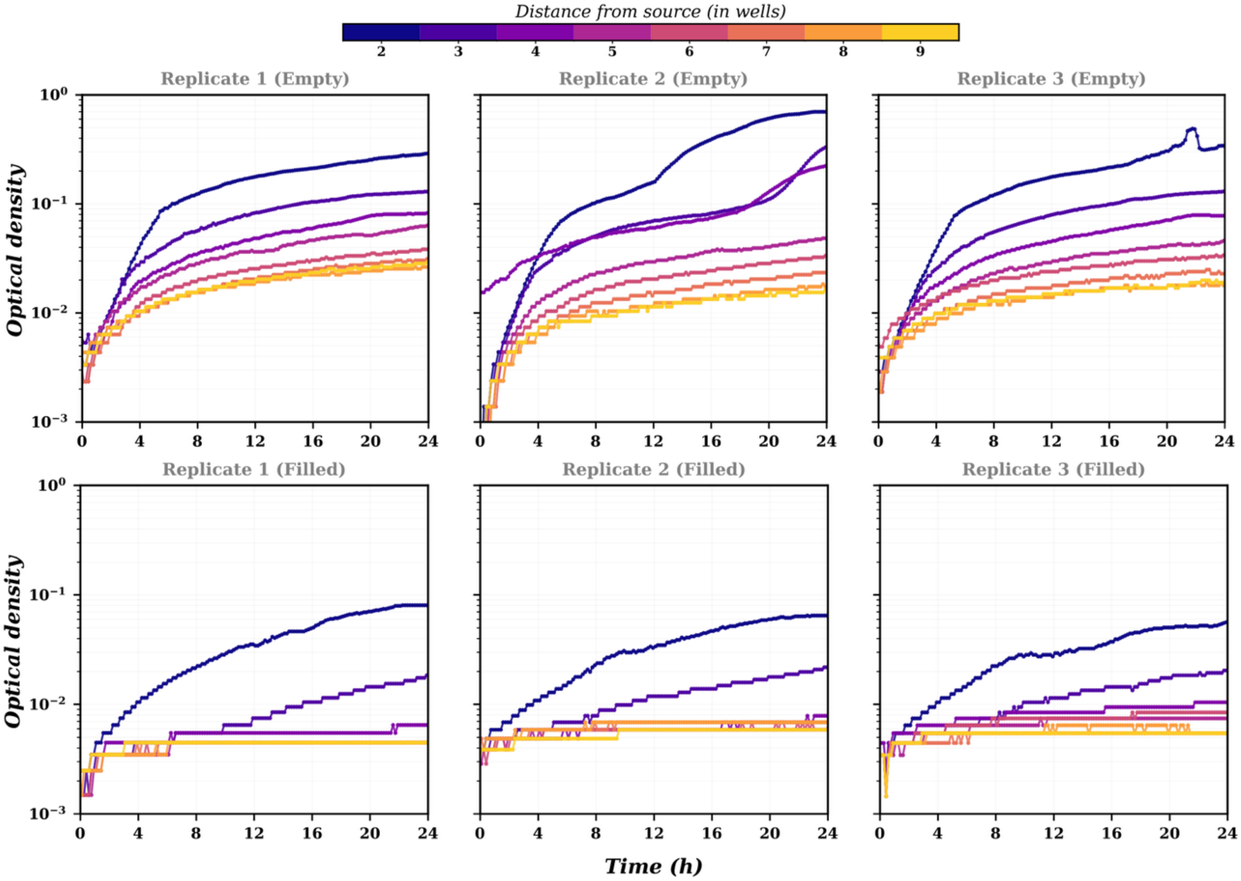



**Figure S5: Individual biological replicates used to calculate biomass yield in Fig. 1f.** Growth curves (OD at 600 nm versus time) for each biological replicate, showing ammonia-supported growth in sink wells. In the top row the surrounding wells were left empty; in the bottom row they were filled with M9 medium.
